# Can Intrinsic C–H Bond Strengths Explain Preferential Peroxidation of Plasmalogens in Ferroptosis?

**DOI:** 10.64898/2026.12.17.774933

**Authors:** K. Mikulska-Ruminska, J.D. Mattock, B. Kleiboeker, Y. Tyurina, V.A. Tyurin, H. Bayır, V. Kagan

## Abstract

Polyunsaturated fatty acid-containing plasmalogens have been implicated in both antioxidant protection and ferroptosis execution, yet the chemical basis of their differential susceptibility to oxidation remains poorly understood. Here, we combine quantum-chemical calculations of C–H bond dissociation enthalpies (BDEs) with a quantitative analysis of previously published experimental data on lipid peroxidation. Our calculations show that the allylic C–H bond adjacent to the sn-1 vinyl ether is approximately 9 kcal mol^−1^ stronger than the bis-allylic C–H bonds of the polyunsaturated sn-2 chain. The nature of the sn-1 linkage (ester, ether, or vinyl ether) has little effect on the calculated sn-2 bis-allylic C–H BDEs (≤0.33 kcal mol^−1^), whereas the conformation of the pentadienyl radical is associated with substantially larger differences (3.5–4.1 kcal mol^−1^). Interestingly, the vinyl ether alters the electronic properties of the parent lipid, consistent with its susceptibility to electrophilic attack. The nearly identical sn-2 bis-allylic C–H BDEs predict similar propagation rate constants for plasmalogen and diacyl phosphatidylethanolamines, in agreement with their similar oxidation by the radical initiator AMVN. In contrast, lipoxygenase-catalyzed oxidation yields substantially more hydroperoxides from plasmalogen than diacyl species. Together, our findings suggest against an antioxidant role for the plasmalogen vinyl ether group and indicate that intrinsic C–H bond strengths alone cannot account for the preferential oxidation of plasmalogens by 15-lipoxygenases, pointing to the importance of substrate recognition and positioning in the catalytic site.

## Introduction

Plasmalogens are highly abundant ether lipids that are found across domains of life. Despite being discovered over a century ago, the biological functions of plasmalogens remain elusive [1]. Because lipids are inherently inert molecules, any specific functions must be based on their i) chemical properties, ii) shape, or iii) specific interactions with enzymes. Particular attention has been focused on the chemical properties of plasmalogens because the characteristic sn-1 vinyl ether group gives rise to a moderately abstractable allylic hydrogen which could theoretically impart an antioxidant function [2–6]. The hypothesis that plasmalogens function as antioxidants lacks support in physiologic conditions, however [7–10]. Furthermore, certain classes of mammalian plasmalogens (e.g., phosphatidylethanolamine (PE) plasmalogens) are strikingly enriched with highly oxidizable sn-2 polyunsaturated fatty acids (PUFA) [11, 12]. Experimental studies of plasmalogen oxidation thus require consideration of the degree of sn-2 carbon-carbon unsaturation and structural characterization of oxidation products [13, 14]. The apparent ability for radical site transfer between the sn-1 and sn-2 chains of PUFA-plasmalogens [15, 16] complicates precise characterization of the initial and rate-limiting step of the oxidation process: hydrogen atom abstraction.

PUFA-PE plasmalogen oxidation was recently shown to contribute to the execution of an oxidative cell death program called ferroptosis [17, 18]. Lipid peroxidation in ferroptosis can undergo non-enzymatic free-radical chain reactions or be catalyzed by enzymes such as 15-lipoxygenases (15-LOXs) [18–22]. The relative contribution of the two routes is still debated [23, 24]. Both mechanisms involve the abstraction of a bis-allylic hydrogen atom from the PUFA chain. In enzymatic reactions, however, substrate recognition and its precise positioning relative to the catalytic iron may further modulate the susceptibility of lipids to oxidation. In ferroptosis, PUFA-PE plasmalogens are oxidized predominantly at their sn-2 PUFA as opposed to the sn-1 vinyl ether. Biochemical data suggest that this may be due to selective interactions between PUFA-PE plasmalogens and 15-LOX [18]. A mechanistic understanding of the observed preference for sn-2 PUFA oxidation in ferroptosis is limited because existing estimates for the bond energies of the plasmalogen vinyl ether allylic hydrogen are based on measurements of smaller molecules (e.g., CH_3_O-CH=CH-CH_3_) [25]. As such, these estimates fail to consider effects of intramolecular radical rearrangements, molecular shape, or interactions between the sn-1 linkage and sn-2 PUFA. An improved understanding of the chemical and biophysical properties of plasmalogens is essential to clarify their role in ferroptosis.

Here, we report quantum-chemical calculations of the relevant C–H bond dissociation enthalpies (BDEs) in model compounds of plasmalogen and diacyl phospholipids and compare them with experimental data on their oxidation. These calculations suggest that the plasmalogen vinyl ether allylic hydrogen is attached by a markedly stronger bond than the sn-2 PUFA bis-allylic hydrogen atoms. Furthermore, the type of sn-1 linkage has a negligible effect on the strength of the sn-2 PUFA bis-allylic C–H bonds and therefore should not change the intrinsic rate of hydrogen abstraction from the sn-2 PUFA, the initiating step of lipid peroxidation in ferroptosis. Interestingly, our data suggest that the bond strength depends much more on the shape of the pentadienyl radical formed after hydrogen abstraction. The calculated differences are consistent with the similar rate of oxidation of plasmalogen and diacyl PE by 2,2′-azobis(2,4-dimethylvaleronitrile) (AMVN)[18]. At the same time, these differences are too small to explain the preferential oxidation of plasmalogen PE over diacyl PE observed during the ferroptotic process [18], suggesting the involvement of additional factors. Together, these results suggest that the preference towards oxidation of PUFA-PE plasmalogens in ferroptosis is due to preferential interactions with 15-LOX rather than a property of the vinyl ether that facilitates hydrogen abstraction.

## Methods

### Model compounds

To reduce computational cost whilst preserving accuracy, the C–H bonds that can be attacked in ester and ether phospholipids were simulated using small model compounds, as shown in **Figure 1a**. (3Z,6Z)-Nona-3,6-diene (C5–H) models the bis-allylic methylene groups of the sn-2 polyunsaturated (e.g. arachidonoyl) chain. (Z)-1-Methoxyhex-1-ene (C3–H) models the allylic C3′–H bond of the plasmalogen sn-1 alk-1′-enyl chain, adjacent to the vinyl ether. (Z)-1-Ethoxyhex-1-ene was included to test the effect of the O-substituent, which in the lipid is the sn-1 carbon of glycerol. (Z)-Hex-3-ene (C2–H) represents a mono-allylic methylene group, and n-hexane (C3–H and C1–H) represents the secondary and primary C–H bonds of saturated alkyl and acyl chains. Each unsaturated model contains the complete π system that is conjugated with the radical center formed upon H-atom abstraction. Additionally, we also selected four reference molecules, propane, propene, 1,4-pentadiene and dimethyl ether (**Figure 1b**), to validate the computational protocol. Experimental BDEs are available for all five of their C–H bonds, and *Active Thermochemical Tables* (ATcT)-derived values are available for four of them (see **Table 1**). Finally, to test directly whether the sn-1 linkage affects the bis-allylic C–H bond of the sn-2 chain, three glycerol-based models were constructed (see **Figure 1c**). All three share an sn-glycerol backbone with an O-methyl group at sn-3 and a (5Z,8Z)-deca-5,8-dienoyl chain (C1–C10 of arachidonate) at sn-2. They differ only in the three-carbon group at sn-1, which is attached as an ester (propanoyl; diacyl model; *left panel* in **Figure 1c**), an ether (propyl; alkyl model; *middle panel* in **Figure 1c**) or a vinyl ether ((Z)-prop-1-enyl; alkenyl model; *right panel* in **Figure 1c**). H-atom abstraction was calculated at C7, the bis-allylic position closest to the glycerol backbone, where any influence of the sn-1 linkage is expected to be largest.

**Figure 1.**
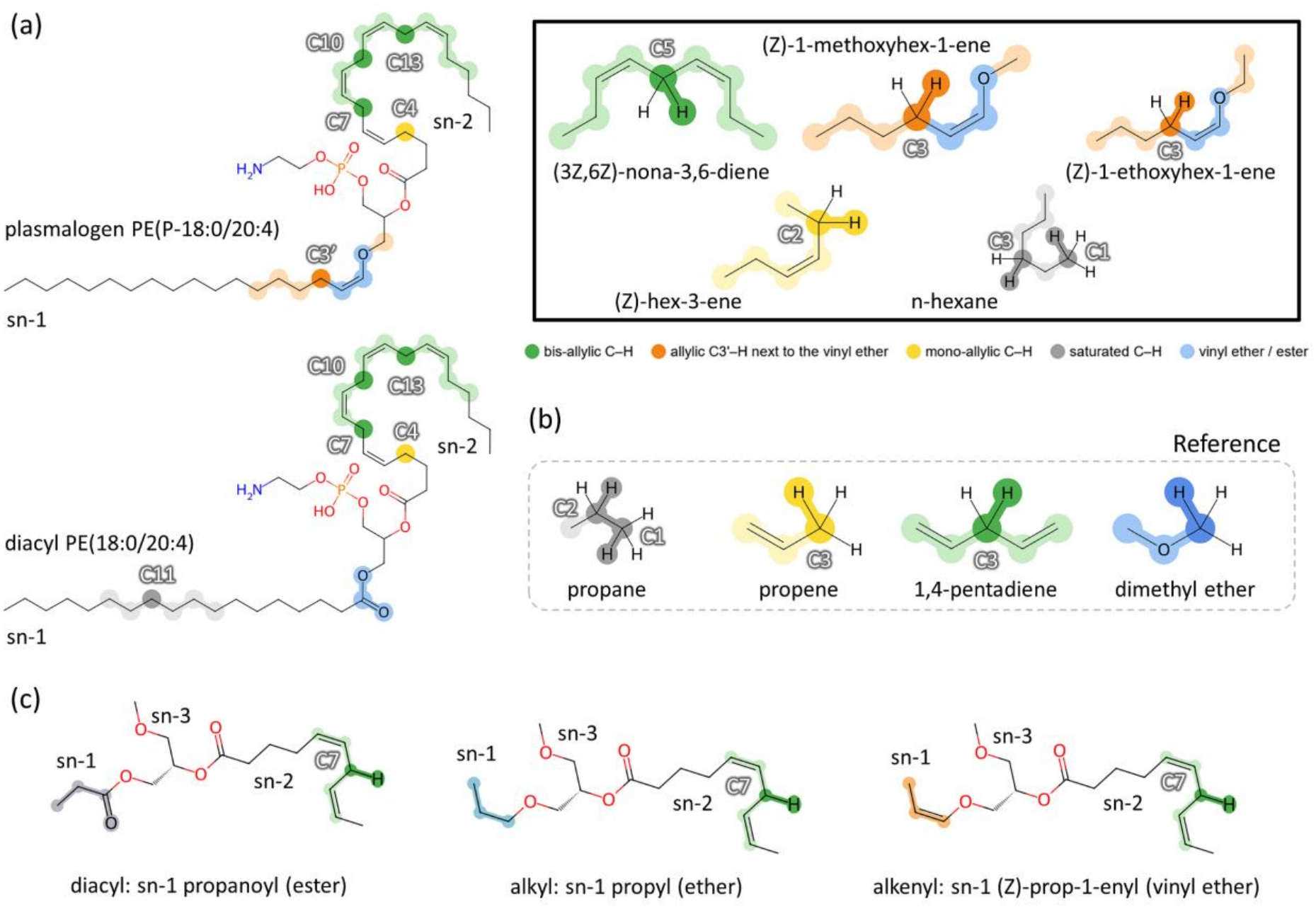
Model compounds used in the calculations. **(a)** Plasmalogen PE(P-18:0/20:4) and diacyl PE(18:0/20:4), with the C–H bond types considered in this study highlighted: *Green*: bis-allylic C–H bonds of the sn-2 arachidonoyl chain (C7, C10 and C13; where C13 is the site of the most frequent H-atom abstraction by 15-LOXs). *Orange*: allylic C3′–H bond adjacent to the plasmalogen sn-1 vinyl ether. *Yellow*: mono-allylic C–H bond (C4). *Grey*: saturated C–H bonds of the sn-1 chain; C11 is shown as an example. *Blue*: vinyl ether or ester linkage at sn-1. In the inset: small model compounds representing each C–H bond type, shaded in the same colors. **(b)** Reference molecules used to validate the computational protocol. **(c)** Glycerol-based models used to test the effect of the sn-1 linkage. Each model carries an O-methyl group at sn-3, a (5Z,8Z)-deca-5,8-dienoyl chain (C1–C10 of arachidonate) at sn-2, and a three-carbon sn-1 group attached as an ester (diacyl), an ether (alkyl), or a vinyl ether (alkenyl). H-atom abstraction was calculated at C7, the bis-allylic position closest to the glycerol backbone, where any influence of the sn-1 linkage would be largest.

**Table 1.**
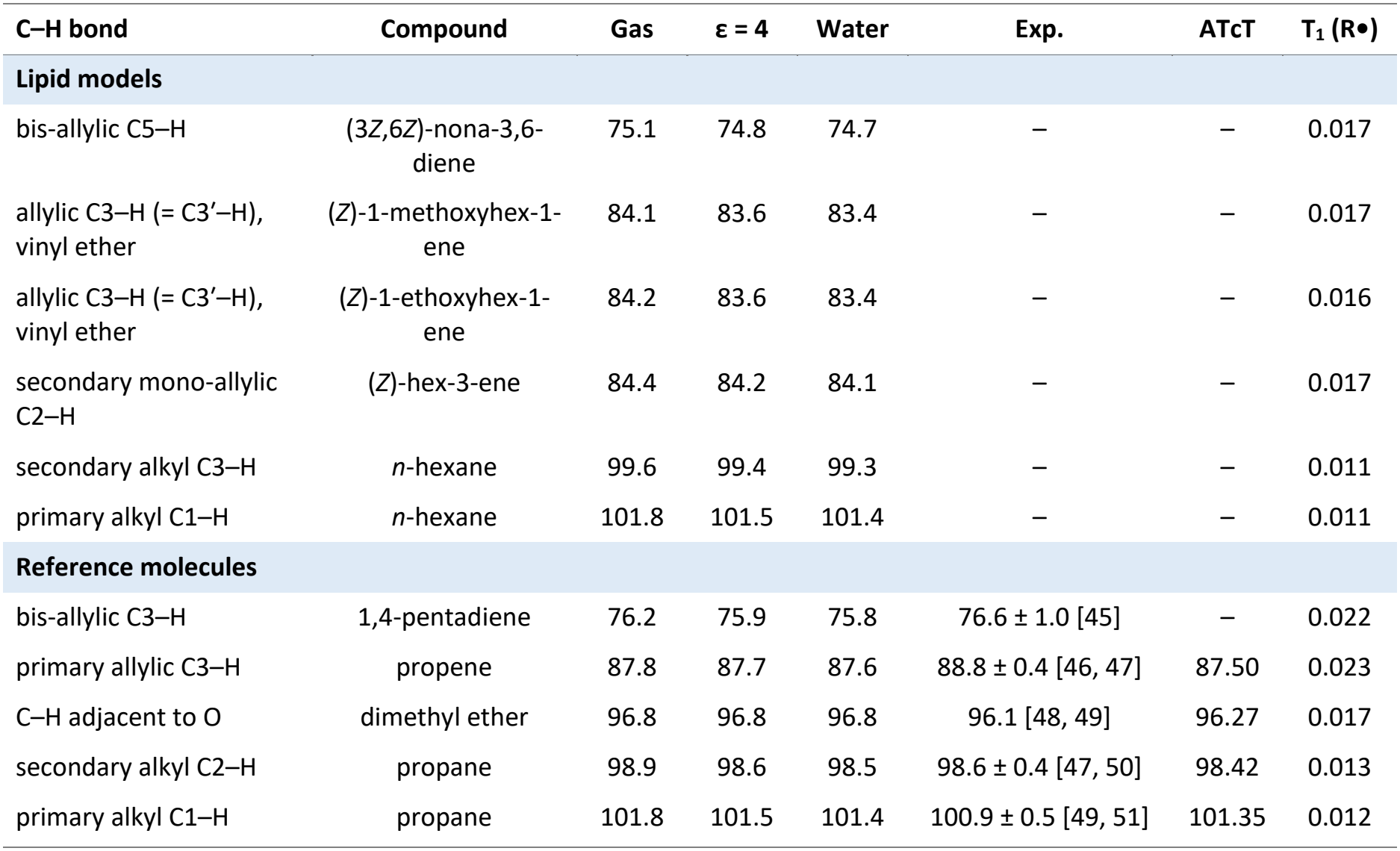
BDE_298_ (kcal mol^−1^) of the C–H bonds of the lipid models and the reference molecules. Gas: DLPNO-CCSD(T_1_)/CBS//r^2^SCAN-3c. ε = 4 and water: gas-phase BDE_298_ plus the solvation contribution ΔΔE_solv_ (CPCM, r^2^SCAN-3c); the solvation of the hydrogen atom is not included, so these values describe relative bond strengths within each medium. Exp.: experimental values with reported uncertainties; ATcT: values derived from ATcT enthalpies of formation at 298.15 K. T_1_: T_1_ diagnostic of the radical (DLPNO-CCSD(T_1_)/def2-TZVPP).

### Quantum-chemical calculations

The calculations were performed with ORCA 6.1.0 [26]. Conformers were generated with the RDKit [27] Python library. The calculations were comprised of several stages: (i) conformer searches to locate low-energy structures, (ii) geometry optimizations and harmonic frequency calculations at the r^2^SCAN-3c level to obtain minimum-energy structures and thermal corrections, (iii) DLPNO-CCSD(T_1_) single-point calculations with two basis sets to obtain electronic energies at the complete-basis-set (CBS) limit (def2-TZVPP only for the glycerol-based models), and finally (iv) single-point calculations with an implicit solvation model to estimate the effect of the environment. The numbers of calculations are presented in **Table S1**. Further computational details are given in the Supporting Information.

### Conformers and geometries

Conformers of each closed-shell molecule were generated with the ETKDGv3 algorithm [28] and minimized with the MMFF94 force field [29]. All structures were optimized in the gas phase at the r^2^SCAN-3c level [30], and harmonic frequencies were calculated numerically (**Table S1**). Structures with imaginary frequencies below −50 cm^−1^ were discarded (13 of 74). Smaller imaginary frequencies, which were attributed to numerical uncertainty associated with shallow torsional modes, were included as real frequencies (|ν|). For each species, the conformer with the lowest r^2^SCAN-3c enthalpy at 298.15 K (electronic energy plus thermal correction as computed by ORCA, which omits imaginary modes) was selected, and coupled-cluster energies were calculated only for these conformers. Thermal corrections to the enthalpy at 298.15 K, including the zero-point vibrational energy, were obtained from unscaled frequencies in the rigid-rotor/harmonic-oscillator approximation.

### Electronic energies

Single-point energies were calculated at the r^2^SCAN-3c geometries with DLPNO-CCSD(T_1_) [31–35] using TightPNO thresholds [36] and the def2-TZVPP and def2-QZVPP [37] basis sets. Hartree–Fock and correlation energies were extrapolated separately to the CBS limit [38]. The T_1_ diagnostic [39] was used to assess the single-reference character of the studied species, while the ⟨S^2^⟩ expectation values of the UHF reference wave functions were examined to evaluate spin contamination.

### Bond dissociation enthalpies

Gas-phase bond dissociation enthalpies at 298.15 K were calculated as *BDE_298_ = [E(R•) + H_corr_(R•)] + [E(H•) + 5/2 RT] − [E(RH) + H_corr_(RH)]*, where *E* is the DLPNO-CCSD(T_1_)/CBS energy (DLPNO-CCSD(T_1_)/def2-TZVPP for the glycerol-based models), *H_corr_* the r^2^SCAN-3c thermal correction and *5/2 RT* the thermal enthalpy of the hydrogen atom.

### Solvation

Solvation effects were estimated with the conductor-like polarizable continuum model (CPCM) [40, 41] at the r^2^SCAN-3c level on the gas-phase geometries, for water (ε = 80.15, n = 1.333) and for a medium of low polarity representing the membrane interior (ε = 4.0, n = 1.44). The solvation contribution to the BDE was calculated as *ΔΔE_solv_ = ΔE_solv_(R•) − ΔE_solv_(RH)*, where *ΔE_solv_* is the difference between the CPCM and gas-phase energies of a species. The solvation of the hydrogen atom was not included; therefore, the resulting values were used to assess relative C–H bond strengths within a given dielectric environment rather than absolute BDE values in solution.

### Reference data

Calculated BDEs of the reference molecules were compared with experimental values (see **Table 1**) and with BDE_298_ values derived from ATcT enthalpies of formation at 298.15 K (ver. 1.228) [42]. Mean signed and mean absolute errors (MSE, MAE) were calculated with errors defined as calculated minus reference values.

### Glycerol-based models

The effect of the sn-1 linkage was evaluated for the bis-allylic C7–H bond of the sn-2 chain (see **Figure 1c**). Four extended conformations of the alkyl model were generated with RDKit (ETKDGv3/MMFF94, **Table S1**). The coordinates of all common atoms were transferred to the diacyl and alkenyl models, so that the three models of each conformation differ only in the sn-1 group. Molecules and radicals were optimized and characterized as described above. Unlike the small models, the glycerol-based models were not reduced to a single lowest-energy conformer. DLPNO-CCSD(T_1_)/def2-TZVPP and CPCM energies were calculated for the individual conformations, and the BDE was obtained separately for each conformation from the molecule and the radical derived from the same starting structure. In this way, the three models were compared at the same conformation, so that differences caused by the conformation of the chain were not attributed to an effect of the sn-1 linkage. The models were compared in pairs with the same starting conformation, and a pair was retained only if the molecules and the radicals of both models had the same conformation after optimization (distance-matrix RMSD of the common core below 0.3 Å). Abstraction of the C7 hydrogen gives a planar pentadienyl radical (C5–C9) in which the C6–C7 and C7–C8 bonds gain partial double-bond character. Depending on the conformation of the parent chain, the radical takes either a W shape or a sickle shape. The shape was assigned from the C5–C6–C7–C8 and C6–C7–C8–C9 dihedral angles: W-shaped when both are approximately 180° (E-type arrangement about both bonds) and sickle-shaped when one is approximately 0° (Z-type arrangement about one bond). Because rotation about these bonds is hindered in the radical, the two shapes do not interconvert as easily as conformers of the parent molecule and are better described as geometric (E/Z) isomers of the radical.

### Experimental data

Experimental data on non-enzymatic and enzymatic peroxidation of diacyl- and alkenyl (plasmalogen)-stearoyl (C18:0)-arachidonoyl (C20:4, ETE)-PE were taken from our previous experimental study [18]. The analysis, performed here, was based on the amounts of hydroperoxy-ETE-PEs (HpETE-PEs), normalized to their respective precursors (pmol nmol^−1^ of precursor). The data included AMVN-induced peroxidation and 15-LOX-1- or 15-LOX-2-catalyzed peroxidation in DOPC liposomes. For enzymatic reactions, the product obtained after 5 min of incubation was analyzed. In the AMVN experiments, the liposomes were incubated with 500 µM AMVN, added as an ethanol solution, for 17 h at 37 °C with vortexing overnight.

The relative extent of lipid peroxidation was expressed as the ratio of the mean product yields for alkenyl- and diacyl-S-ETE-PE. For AMVN-induced peroxidation, ratios were calculated both before and after subtraction of the corresponding control means obtained in the absence of AMVN. Approximate 95% confidence intervals were calculated on the natural logarithmic scale using the delta method and the Welch–Satterthwaite approximation, assuming independent experimental groups.

### Comparison with experiment

The predicted ratio of propagation rate constants was estimated from the calculated BDE differences (ΔBDE) for the bis-allylic C7–H bond in matched glycerol-based models, in which the molecules and radicals have the same core geometry, using the empirical relationship reported by *Pratt et al.* [43]. The primary comparison was based on gas-phase BDEs, while continuum-corrected BDEs were additionally considered in a sensitivity analysis. The predicted propagation rate ratio was compared with the experimentally determined product yield ratios. Detailed equations, mathematical derivations, and the underlying statistical and kinetic assumptions are provided in the Supporting Information (**Supplementary Material**).

## Results and discussion

Lipid peroxidation begins with the abstraction of a hydrogen atom from a C–H bond, most often at a bis-allylic position of a PUFA chain. How readily this step occurs depends largely on the strength of the broken bond, expressed as its bond dissociation enthalpy (BDE) [43, 44]. PE plasmalogens and diacyl PE differ only in the linkage at the sn-1 position, where plasmalogens carry a vinyl ether instead of an ester. Literature BDE values for the relevant C–H bonds come from different sources and methods, and their uncertainties overlap (81 ± 8 kcal mol^−1^ for the C3′–H bond next to the vinyl ether and 78 ± 3 kcal mol^−1^ for the bis-allylic C–H bond [25]). These values therefore cannot clearly show whether the vinyl ether changes the susceptibility of PE to hydrogen abstraction. To resolve this, we calculated all BDEs at a single, consistent level of theory. Two questions were addressed here: (i) whether the vinyl ether creates a C–H bond weaker than the bis-allylic C–H bonds of the sn-2 PUFA chain, and (ii) whether the type of sn-1 linkage (ester, ether, or vinyl ether) changes the strength of these bis-allylic bonds. Question (i) was answered with small model compounds (**Figure 1a-b**), and question (ii) with glycerol-based models that carry the sn-1 linkages of diacyl-, alkyl- and alkenyl-PE (**Figure 1c**). Water and the membrane interior are also considered and represented by a dielectric continuum. These calculations describe the intrinsic properties of the model compounds to non-enzymatic oxidation.

### Small-model calculations show that the plasmalogen C3′–H bond is approximately 9 kcal mol^−1^ stronger than the bis-allylic C–H bonds

Initial calculations focused on whether the vinyl ether of plasmalogens PE creates a C–H bond that could compete with the bis-allylic C–H bonds of the sn-2 PUFA chain as a site of hydrogen-atom abstraction. Gas-phase BDE_298_ values were calculated for eleven C–H bonds. Six of them belong to the lipid models (**Figure 1a**): the bis-allylic C–H bond of the polyunsaturated sn-2 chain, the allylic C3′–H bond adjacent to the plasmalogen vinyl ether (with an O-methyl and an O-ethyl substituent), a secondary mono-allylic C–H bond, and secondary and primary C–H bonds of a saturated chain. These models served to rank the C–H bonds that radicals can attack in ester and ether phospholipids and to quantify the differences between them. The other five bonds belong to four reference molecules (**Figure 1b**): propane (a secondary and a primary C–H bond), propene, 1,4-pentadiene and dimethyl ether. These molecules were used to assess the accuracy of the protocol. Experimental BDEs are available for all five bonds, and values from the Active Thermochemical Tables (ATcT) for all except 1,4-pentadiene (**Table 1**). The effect of the environment was also estimated for a low-polarity medium (ε = 4) and water.

**Figure 2** shows the gas-phase BDE_298_ values of all eleven C–H bonds (structures in **Figure 1a-b**), ordered from the weakest to the strongest. The values are also listed in **Table 1**. As the results show, the bis-allylic C–H bond of the PUFA model is the weakest (75.1 kcal mol^−1^), followed closely by the bis-allylic C–H bond of 1,4-pentadiene (76.2 kcal mol^−1^). These two bonds form a separate group (*red dashed frame* in **Figure 2**). The allylic C–H bonds form a second group (*blue frame*). This group includes the C3′–H bond next to the vinyl ether (84.1 and 84.2 kcal mol^−1^ for the O-methyl and O-ethyl models), together with the secondary mono-allylic C–H bond of (Z)-hex-3-ene (84.4 kcal mol^−1^) and the primary allylic C–H bond of propene (87.8 kcal mol^−1^). Notably, the C3′–H bond is only 0.3 kcal mol^−1^ weaker than the secondary allylic C–H bond of (Z)-hex-3-ene, i.e., almost as strong as an ordinary allylic C–H bond. The vinyl ether oxygen at the far end of the allyl system therefore weakens it only slightly. The third group (*green frame*) contains the strongest bonds: the C–H bond adjacent to the ether oxygen of dimethyl ether (96.8 kcal mol^-1^) and the saturated C–H bonds (98.9–101.8 kcal mol^−1^). The order is the same for medium mimicking membrane interior (ε = 4) and for water (see **Table 1**). Overall, the C3′–H bond is 9.0 kcal mol^−1^ stronger than the bis-allylic C–H bond of the PUFA model (arrow in **Figure 2**). In terms of intrinsic bond strength, the C3′–H bond is therefore a much less favorable site of hydrogen abstraction than the bis-allylic positions. Notably, this conclusion applies to the isolated molecules and does not take into account potential positioning in an enzyme active site.

**Figure 2.**
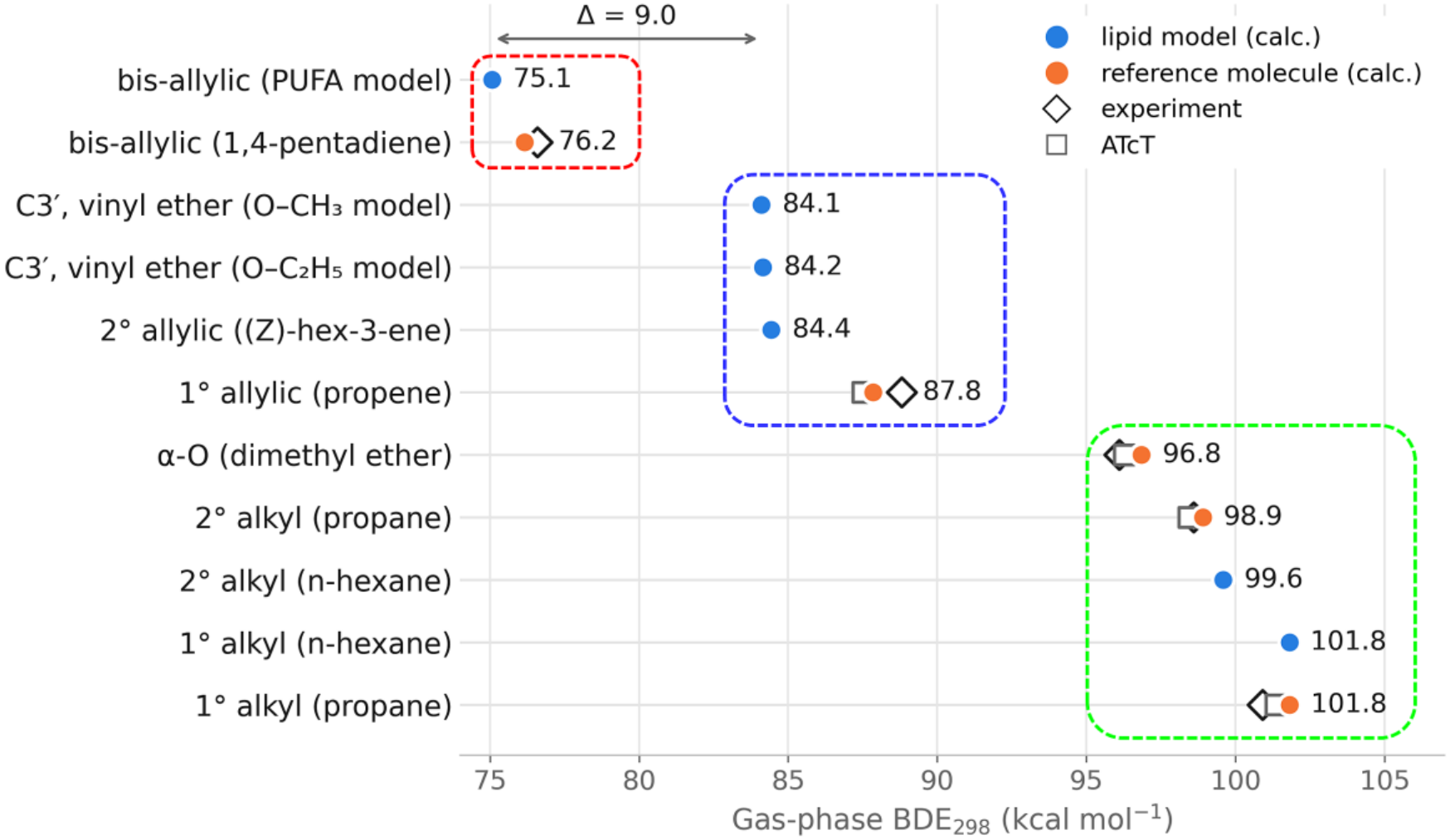
Gas-phase BDE_298_ of the C–H bonds calculated at the DLPNO-CCSD(T_1_)/CBS//r^2^SCAN-3c level and ordered from the weakest to the strongest bond. Filled circles denote calculated values for the lipid models (*in blue*) and the reference molecules (*in orange*). *Open diamonds* represent experimental values (listed in **Table 1**) while *open squares* denote values derived from ATcT enthalpies of formation described in **Methods**. The arrow indicates the difference between the allylic C3′–H bond adjacent to the vinyl ether and the bis-allylic C–H bond of the PUFA model.

To compare the bond types directly, we further calculated the differences between their BDE values in the gas phase, in a low-polarity medium (ε = 4) and in water (**Table S2**). In the gas phase, the C3′–H bond adjacent to the vinyl ether is 9.03 kcal mol^−1^ stronger than the bis-allylic C–H bond of the PUFA model, but only 0.33 kcal mol^−1^ weaker than the mono-allylic C–H bond of (Z)-hex-3-ene. In the low-polarity medium and in water, all BDE values decrease by 0.06-0.74 kcal mol^-1^, and the ranking of the bond strengths remains the same. The difference between the C3′–H and bis-allylic bonds decreases only slightly, to 8.78 kcal mol^−1^ at ε = 4 and 8.69 kcal mol^−1^ in water. This suggests that the environment does not change the conclusions drawn from the gas-phase values.

Additionally, it was necessary to confirm whether the size of the models and the choice of method affect our results. Replacing the O-methyl group with an O-ethyl group changed the C3′–H BDE by only +0.05 kcal mol^−1^, which shows that the smaller model is sufficient. The bis-allylic C–H bond of the PUFA model is 1.09 kcal mol^-1^ weaker than that of 1,4-pentadiene, which reflects the alkyl substituents on the terminal carbons of the pentadienyl radical. Moreover, the T_1_ diagnostics (0.008-0.010 for the molecules and 0.011–0.023 for the radicals, the latter listed in **Table 1**) indicate that all species are adequately described by the single-reference coupled-cluster method. The UHF reference wave functions of the delocalized radicals show the spin contamination typical of such systems (⟨S²⟩ = 0.94– 0.95 for the allylic and 1.16–1.17 for the bis-allylic radicals, compared with 0.75 for a pure doublet). However, the propene and 1,4-pentadiene radicals show the same contamination, and their BDE values still agree with experiment.

Next, to confirm the accuracy of the applied protocol, BDE_298_ values were calculated for five C–H bonds of reference molecules (**Figure 1b**) and compared with experimental and ATcT values (**Table S3**, **Figure 2**). The calculated values deviate from experiment by −1.0 to +0.9 kcal mol^−1^, with a mean signed error (MSE) of +0.11 kcal mol^−1^ and a mean absolute error (MAE) of 0.67 kcal mol^−1^. The bis-allylic C–H bond of 1,4-pentadiene, the closest analogue of the bis-allylic positions of PUFA, is reproduced within the experimental uncertainty (76.2 vs. 76.6 ± 1.0 kcal mol^−1^). ATcT values are available for the remaining four bonds. Relative to these values, all calculated BDEs are higher by 0.3–0.6 kcal mol^−1^ (MSE = MAE = 0.47 kcal mol^−1^). These deviations are an order of magnitude smaller than the 9 kcal mol^−1^ difference between the C3′–H and bis-allylic C–H bonds. Furthermore, this BDE difference was largely insensitive to the basis set, varying by less than 0.1 kcal mol^−1^ between def2-TZVPP, def2-QZVPP, and the CBS limit.

### Glycerol-based models indicate that the sn-1 linkage does not change the strength of the bis-allylic C–H bond

Further investigations focused on whether the type of sn-1 linkage changes the strength of the bis-allylic C–H bonds of the sn-2 PUFA chain. To answer this, we calculated the BDE_298_ of the bis-allylic C7–H bond in three glycerol-based models that differ only in the linkage at the sn-1 position: an ester (diacyl), an ether (alkyl) and a vinyl ether (alkenyl) (**Figure 1c**). Each model was built in four starting conformations. Within each conformation, the atoms of the common core had identical coordinates in all three models, so the starting structures differed only at the sn-1 position. Single-point energies were calculated at the DLPNO-CCSD(T_1_)/def2-TZVPP level.

**Figure 3a** shows the BDE_298_ values for all conformers included in the analysis. **Table 2a** lists the same values together with the r^2^SCAN-3c results, the values for ε = 4 and water, and the T_1_ diagnostics of the radicals. As the results show, the values fall into two distinct groups that correspond to two shapes of the pentadienyl radical formed at C5–C9 after hydrogen abstraction. When the radical adopts a W shape (*blue inset*, **Figure 3a**), the BDE is 74.1–74.5 kcal mol^−1^. When it adopts a sickle shape, with one cis arrangement at either the C6–C7 or C7-C8 bond (*orange inset*, **Figure 3a**), the BDE is 77.9–78.5 kcal mol^−1^. Within the same model, the sickle shape raises the BDE by 3.5–4.1 kcal mol^−1^ relative to the W shape. The values for the W-shaped radicals agree well with the BDE of the bis-allylic C–H bond in the small PUFA model calculated with the same basis set (74.1 kcal mol^−1^).

**Figure 3.**
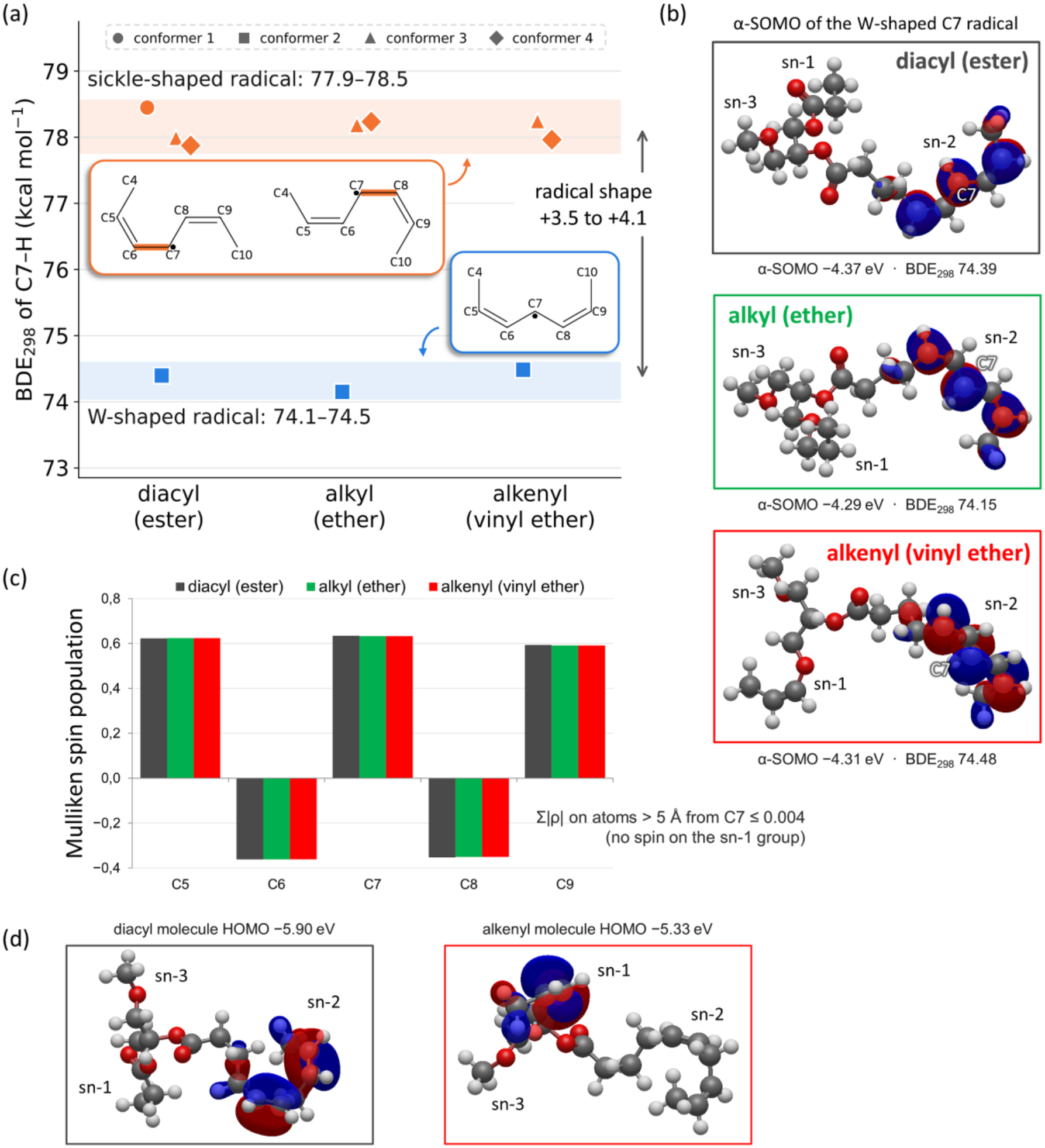
Effect of the sn-1 linkage on the bis-allylic C7–H bond and on the electronic structure of the glycerol-based models with an ester (diacyl), ether (alkyl) or vinyl ether (alkenyl) linkage at sn-1. **(a)** BDE_298_ of the bis-allylic C7–H bond in the glycerol-based models with an ester (diacyl), ether (alkyl), and vinyl ether (alkenyl) linkage at sn-1, calculated at the DLPNO-CCSD(T_1_)/def2-TZVPP//r^2^SCAN-3c level in the gas phase. Colors indicate the shape of the pentadienyl radical formed at C5-C9: W-shaped (*in blue*) or sickle-shaped (*in orange*; cis arrangement at C6–C7 or C7–C8). Markers indicate the starting conformation, which is the same in all three models. Shaded bands show the range of values for each radical shape, and the arrow shows the effect of the radical shape within the same model (in kcal mol^−1^). (b) α-SOMO of the W-shaped C7 radical in conformation 2 of each model, with its orbital energy and the C7–H BDE_298_. The orbital is confined to the C5–C9 fragment of the sn-2 chain. (c) Mulliken spin populations on C5–C9 of the same radicals. The sum of absolute spin populations on atoms more than 5 Å from C7, which include the whole sn-1 group, does not exceed 0.004. (d) HOMO of the parent diacyl and alkenyl molecules in conformation 2. In the diacyl model the HOMO lies on the sn-2 chain, whereas in the alkenyl model it is located on the sn-1 vinyl ether and lies 0.57 eV higher. Orbitals and spin populations were calculated with r^2^SCAN-3c (UKS for radicals, RKS for molecules), and orbital energies are used only qualitatively. Isosurfaces are shown with positive and negative phases in *red* and *blue*, respectively.

**Table 2.**
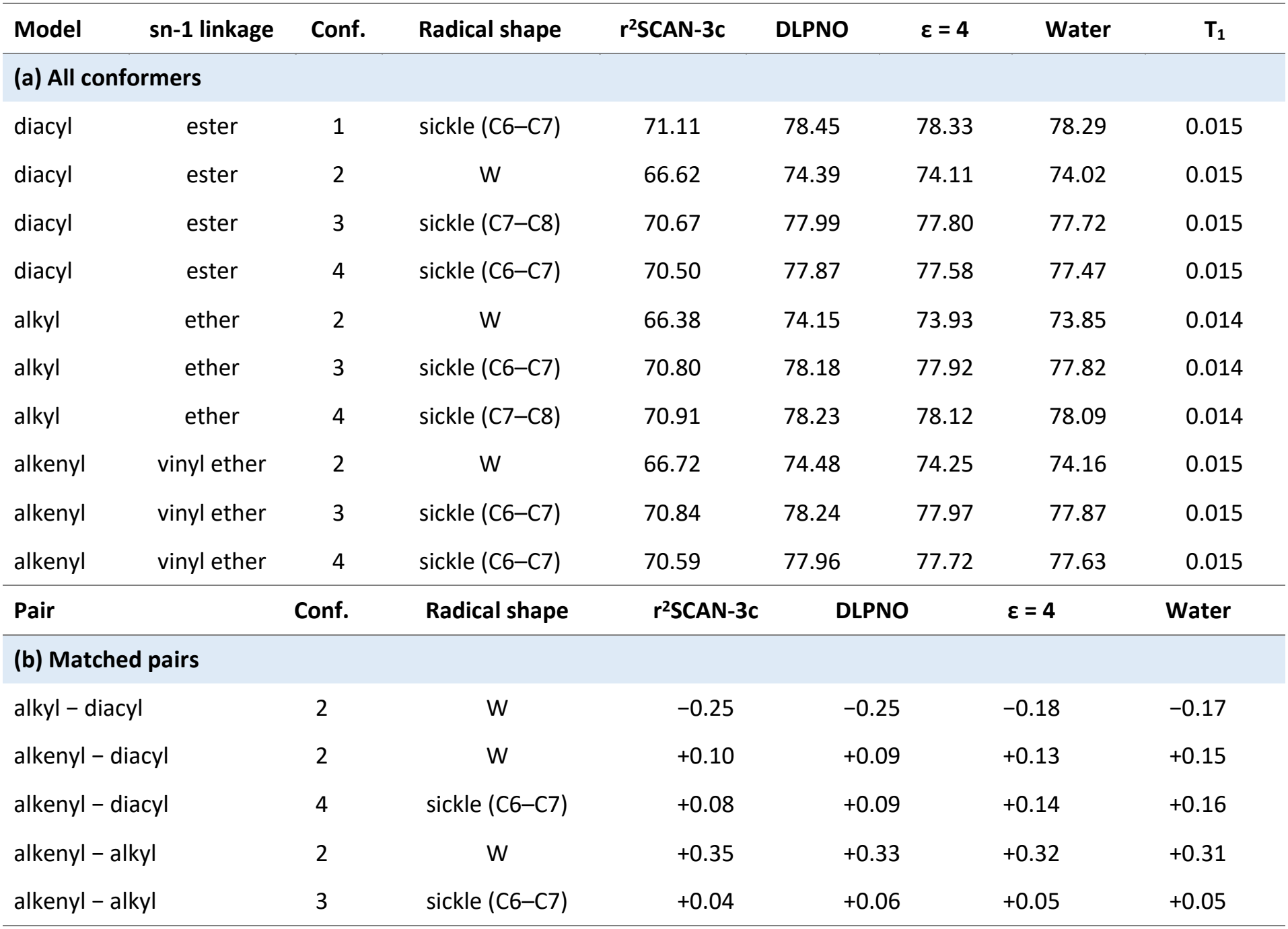
BDE_298_ (kcal mol^−1^) of the bis-allylic C7–H bond in the glycerol-based models. (a) All conformers. r^2^SCAN-3c and DLPNO: gas-phase values at the r^2^SCAN-3c and DLPNO-CCSD(T_1_)/def2-TZVPP//r^2^SCAN-3c levels. ε = 4 and water: DLPNO value plus the solvation contribution ΔΔE_solv_ (CPCM, r^2^SCAN-3c); the solvation of the hydrogen atom is not included. Radical shape: W, or sickle with a cis arrangement at C6–C7 or C7–C8. T_1_: T_1_ diagnostic of the radical. Conformation 1 is not listed for the alkyl model (the DLPNO calculation of the radical did not complete) and for the alkenyl model (the molecule retained an imaginary frequency). Neither would form an additional matched pair with the diacyl model, and the W-shaped alkenyl–alkyl pair is already represented by conformation 2. The missing conformations are unlikely to affect the conclusions. **(b)** Differences between models in matched pairs, in which both the molecules and the radicals have the same core geometry (dRMSD < 0.3 Å). Differences were calculated from unrounded values.

Given the substantial effect of radical conformation on BDE, the effect of the sn-1 linkage was assessed using conformationally matched pairs of models. The parent molecules and their corresponding radicals were optimized independently, allowing for structural relaxation upon hydrogen abstraction. Pairs were retained only when the geometries of the common core were similar between the two models for both the parent molecules and the radicals (dRMSD < 0.3 Å). Five such pairs were obtained (**Table 2b**). In these pairs, the BDE values differ by only 0.06–0.33 kcal mol^−1^. The alkenyl and diacyl models differ by +0.09 kcal mol^−1^, both for the W-shaped and for the sickle-shaped radical. The alkenyl and alkyl models differ by +0.33 (W) and +0.06 kcal mol^-1^ (sickle), and the alkyl and diacyl models by −0.25 kcal mol^−1^ (W). The r^2^SCAN-3c values give the same differences within 0.03 kcal mol^−1^, and in the low-polarity continuum and in water the differences change by less than 0.1 kcal mol^−1^. Thus, the type of sn-1 linkage changes the strength of the bis-allylic C7–H bond by at most 0.33 kcal mol^−1^, an order of magnitude less than the shape of the radical.

This small effect is consistent with the structure of the models. The pentadienyl radical is separated from the sn-1 group by the saturated C2–C4 segment and the sn-2 ester group, and in all optimized structures the sn-1 group remains at least 5.5 Å away from C4–C10. The electronic structure of the radical was calculated using the Linear Combination of Atomic Orbitals (LCAO) and leads to the same conclusion. In conformation 2, the only conformation in which all three models gave the W-shaped radical, the α-spin singly occupied molecular orbital (α-SOMO) is confined to the C5–C9 fragment in all three models, and its energy varies by less than 0.1 eV (**Figure 3b**). The Mulliken spin populations show the same alternating pattern, with about 0.59–0.63 on C5, C7 and C9 and about −0.35 to –0.36 on C6 and C8 (**Figure 3c**). Atoms more than 5 Å from C7, including the whole sn-1 group, carry a total absolute spin population of no more than 0.004, suggesting that the unpaired electron does not extend to the sn-1 group. Since C7 is the bis-allylic position closest to the glycerol backbone, the influence of the sn-1 linkage on more distant positions such as C10 and C13 should be even smaller. Structures and frontier orbitals of all conformations are shown in **Figures S1–S3**. The sn-1 linkage does, however, change the electronic structure of the parent molecule. In the diacyl model, the highest occupied molecular orbital (HOMO) lies on the sn-2 chain, whereas in the alkenyl model it is located on the sn-1 vinyl ether and is 0.57 eV higher in energy (**Figure 3d**). The localization of the HOMO on the vinyl ether is consistent with its known susceptibility to electrophilic attack [52].

A different picture emerges when considering hydrogen atom abstraction. The C3′–H bond adjacent to the vinyl ether is 9.0 kcal mol^−1^ stronger than the bis-allylic C–H bond (**Figure 2**), making hydrogen atom abstraction from the sn-2 PUFA chain thermodynamically more favorable. Our results thus do not support the proposed antioxidant role of the vinyl ether through preferential hydrogen atom donation [2–6]. Consistent with these findings, AMVN-initiated oxidation proceeds orders of magnitude more readily at the sn-2 PUFA than the sn-1 vinyl ether of PE plasmalogens [18]. Other mechanisms underlying the potential antioxidant activity of plasmalogens, however, cannot be excluded.

### Intrinsic C–H bond strengths do not explain the preferential oxidation of plasmalogens by 15-lipoxygenases

In order to assess whether the differences in C–H bond strengths obtained from the quantum-chemical approach are consistent with the experimental observations, we analyze our previously published data on non-enzymatic and enzymatic peroxidation of diacyl- and alkenyl-S-ETE-PE [18]. Using the empirical relationship between C–H BDEs and propagation rate constants established by *Pratt et al.* [43], we estimated the relative susceptibility of the two lipids to radical-chain peroxidation.

As shown in **Table 2b**, the gas-phase BDE of the bis-allylic C7–H bond in the alkenyl model is only 0.09 kcal mol⁻¹ higher than that in the diacyl model, independently of whether the resulting pentadienyl radical adopts a W-shaped or sickle-shaped conformation (**Figure 3**). This difference translates into a predicted propagation rate ratio of 0.956 (see **Supplementary Material**), indicating that the two lipid models have very similar intrinsic thermochemical properties with respect to hydrogen abstraction. AMVN, a lipophilic radical initiator, provides a source of radicals for the initiation of lipid peroxidation, whereas subsequent propagation involves hydrogen atom abstraction by lipid peroxyl radicals. Assuming comparable initiation and termination kinetics and limited substrate conversion, the ratio of normalized hydroperoxide yields provides an approximation of the ratio of propagation rate constants (see **Supplementary Material**). The predicted ratio is consistent with the experimental data obtained for AMVN-induced lipid peroxidation (**Figure 4**). The ratios of alkenyl- to diacyl-S-HpETE-PE yields were 1.041 and 1.015 before and after subtraction of the corresponding control values (see **Supplementary Material**), respectively. The predicted propagation rate ratio falls within the approximate 95% confidence intervals of both experimental estimates (*in blue*, **Figure 4**). At the same time, a markedly different pattern was observed for enzymatic lipid peroxidation with involvement of 15-LOXs. The ratios of alkenyl- to diacyl-S-HpETE-PE yields reached 1.94 and 5.03 for 15-LOX-1 and 15-LOX-2, respectively, in DOPC liposomes, and 1.71 for 15-LOX-2 in liposomes prepared from HT22 cell lipids (*in red*, **Figure 4**). These differences cannot be explained by the small differences in the calculated bis-allylic C–H BDE values. Instead, they are consistent with our previous molecular dynamics studies [18], which demonstrated that the chemical nature of the sn-1 linkage influences substrate conformation and the productive positioning of the oxidizable sn-2 PUFA within the catalytic site of 15-LOX. Taken together, the quantum-chemical calculations and experimental data support a distinction between the intrinsic thermochemical susceptibility of phospholipids to hydrogen abstraction and their catalytic competence as substrates of lipoxygenases.

**Figure 4.**
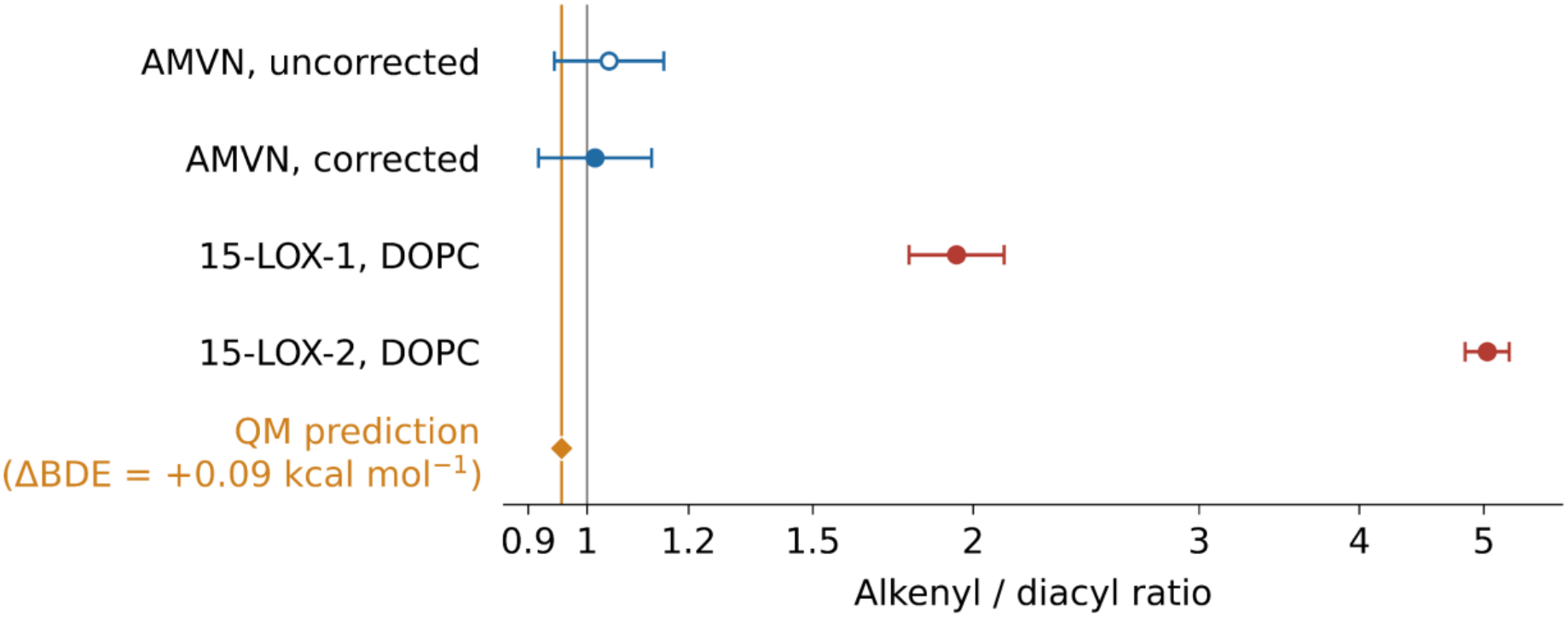
Comparison of quantum-chemical predictions with experimental data on non-enzymatic and enzymatic lipid peroxidation. *Blue* and *red circles* represent the ratios of mean alkenyl- to diacyl-S-HpETE-PE yields obtained for AMVN-induced and 15-LOX-catalyzed peroxidation, respectively. *Open* and *filled blue circles* indicate AMVN data before and after subtraction of the corresponding control values. Experimental data were taken from [18] (n = 3–4 independent experiments), with enzymatic product yields determined after 5 min of incubation. Horizontal error bars represent approximate 95% confidence intervals. The orange diamond and vertical line indicate the predicted ratio of propagation rate constants derived from the calculated gas-phase BDE difference for the bis-allylic C7–H bond (ΔBDE = +0.09 kcal mol^−1^) using the empirical relationship reported by *Pratt et al.* [43]. The gray vertical line indicates a ratio of unity. The horizontal axis is logarithmic. Uncertainty associated with the theoretical prediction is not shown.

## Conclusions

Ferroptotic lipid peroxidation (LPO) may proceed via enzymatic and non-enzymatic mechanisms. The participation of lipoxygenases in the generation of pro-ferroptotic signals has been demonstrated in several systems [18–21]. One of the central unresolved questions is whether these mechanisms operate simultaneously or consecutively, or which of them dominates at various stages. Both are initiated by hydrogen abstraction from a C–H bond of an oxidizable lipid. In non-enzymatic LPO, the site and rate of this step are governed mainly by the strength of the C–H bonds, whereas in enzymatic LPO they also depend on the positioning of the substrate relative to the catalytic iron. The aim of these studies was to determine whether the vinyl ether of PE plasmalogens changes the intrinsic susceptibility of their C–H bonds to hydrogen abstraction compared with diacyl PE. Here, we calculated the bond dissociation enthalpies of the C–H bonds that can be attacked in plasmalogen and diacyl PE, using small model compounds, reference molecules with known experimental values, and larger glycerol-based models.

Our results show that the vinyl ether does not create a C–H bond weaker than the bis-allylic C–H bonds of the sn-2 chain. The allylic C3′–H bond adjacent to the vinyl ether is ∼9 kcal mol^−1^ stronger than the bis-allylic C–H bonds and is essentially indistinguishable from an ordinary allylic C–H bond, in contrast to earlier estimates [25]. Thus, the bis-allylic positions remain the weakest C–H bonds in both plasmalogen and diacyl PE. Interestingly, our calculations also show that the type of sn-1 linkage (ester, ether, or vinyl ether) has practically no effect on the strength of the bis-allylic sn-2 C–H bond (≤ 0.33 kcal mol^−1^). In contrast, the conformation of the sn-2 chain, which determines the shape of the pentadienyl radical, changes the bis-allylic C-H bond strength by 3.5–4.1 kcal mol^−1^. These relationships were preserved in the gas phase, in a low-polarity medium mimicking the membrane interior, and in water. Despite its negligible effect on the strength of the bis-allylic C–H bonds, the vinyl ether alters the electronic properties of the parent molecule, with the localization of the HOMO on this moiety being consistent with its known susceptibility to electrophilic attack. Our results are in good agreement with experimental data and available literature. The calculated BDE values of the reference molecules reproduced the experimental and ATcT values within 1 kcal mol^−1^, and the values for the lipid models fell within the ranges reported previously. They are also consistent with the established role of bis-allylic carbons as the primary sites of hydrogen abstraction in LPO, and with our finding that AMVN-induced peroxidation of sn-2 ETE occurs to approximately the same extent in alkenyl- and diacyl-S-ETE-PE [18].

Because our calculations describe the non-enzymatic chemistry of isolated molecules, they allow us to raise the question of whether the ∼1.7- to 5.0-fold higher product yields in the 15-LOX-catalyzed oxidation of alkenyl-S-ETE-PE compared with diacyl-S-ETE-PE [18] can be explained by the chemistry of the C–H bonds alone. Our results clearly indicate that it cannot. PE plasmalogens possess no additional, more readily abstractable C–H bond, and the bis-allylic C–H bonds of their sn-2 chain are as strong as those in diacyl PE. Since C7, the position studied here, is the bis-allylic position closest to the glycerol backbone, this conclusion is expected to also apply to C13, the most common site of hydrogen abstraction by 15-LOX. Thus, the preference of 15-LOX for PE plasmalogens most likely originates from the binding and positioning of the substrate in the catalytic cavity, as revealed by our molecular dynamics simulations [18, 19]. Overall, the sn-2 chains of plasmalogen and diacyl PE are similarly susceptible to hydrogen abstraction, and the difference between these lipids observed in the 15-LOX-catalyzed reaction is therefore attributable to the enzyme rather than to the chemistry of the substrate.

## Data availability

The data supporting the findings of this study are available from the corresponding author upon reasonable request.

## Acknowledgments

This work was supported by Polish National Science Centre no. 2022/46/E/ST4/00053, K.M.-R, and NIH (AI156924 V.E.K., AI156923 H.B., CA272946 V.E.K., CA165065 V.E.K., CA243142 V.E.K., AI145406 V.E.K., NS076511 V.E.K., H.B., HL174611 V.E.K., H.B., GM144300 B.K., AG021885 B.K.), NYFIRST135896 H.B. During the preparation of this work, the authors used Claude (Anthropic; Claude Opus 5.5) to assist in discussing the computational protocol and to propose an initial framework for relating experimentally measured hydroperoxide yields to theoretically estimated propagation rate constants. The authors independently evaluated and verified the underlying methodology and take full responsibility for the accuracy, interpretation, and conclusions of the work.

