## Supplementary Material for "Can Intrinsic C–H Bond Strengths Explain Preferential Peroxidation of Plasmalogens in Ferroptosis?"

*e-mail: karolamik@fizyka.umk.pl (K.M-R), kagan@pitt.edu (V.K.)


#### I. Supplementary Methods

**Conformer generation.** For each closed-shell molecule, 300 ETKDGv3 embeddings were generated. Up to six conformers within 4 kcal $mol^{-1}$ of the MMFF94 minimum and differing by more than 0.25 Å in heavy-atom RMSD were retained. Radicals were built from each retained conformer by removing the hydrogen atom of interest.

**Geometry optimization and thermal corrections.** Geometry optimizations used restricted Kohn–Sham for closed-shell molecules and unrestricted Kohn–Sham for doublet radicals, with the TightOpt, TightSCF and DefGrid3 settings (**Table S1**). Omitting a small imaginary mode, as ORCA does by default, lowers the enthalpy of a structure by about 0.6 kcal $mol^{-1}$ (≈RT). Treating it as real keeps $3N - 6$ vibrational modes for every structure. For structures without imaginary frequencies, both procedures give identical thermal corrections. Treating the small imaginary modes as real frequencies already in the selection would change the selected conformer for two of the 20 species; based on the $r^2$SCAN-3c enthalpies, the corresponding BDEs would change by less than 0.1 kcal $mol^{-1}$.

**Coupled-cluster calculations.** The frozen-core approximation and the def2-TZVPP/C and def2-QZVPP/C auxiliary basis sets [1, 2] were used. RHF and UHF reference wave functions were used for closed-shell molecules and radicals, respectively. The CBS extrapolation used $E_{HF}(X) = E_{HF}(CBS) + A\ exp(-\alpha\sqrt{X})$ and $E_{corr}(X) = E_{corr}(CBS) + B\ X^{-\beta}$, with $X = 3$ (def2-TZVPP), $X = 4$ (def2-QZVPP), $\alpha = 7.88$ and $\beta = 2.97$. The energy of the hydrogen atom was calculated at the UHF level with the same basis sets and extrapolated in the same way. The full LMP2 guess, which ORCA uses by default for closed-shell TightPNO calculations but which is not available for open-shell species, was switched off for the closed-shell molecules (UseFullLMP2Guess false), so that molecules and radicals were treated in the same way. Switching off the full LMP2 guess lowered the BDEs by 0.12–0.67 kcal $mol^{-1}$ for the small models and by 1.65–1.91 kcal $mol^{-1}$ for the glycerol-based models. The differences listed in Table S2 changed by at most 0.30 kcal $mol^{-1}$ (by 0.03 kcal mol−1 for the C3′–H − bis-allylic difference), and the matched-pair differences in Table 2b by at most 0.17 kcal $mol^{-1}$.

**Solvation.** The value $\varepsilon = 4.0$ is commonly used for the low-polarity interior of proteins and lipid bilayers and lies between the dielectric constant of the hydrocarbon core of a bilayer ($\varepsilon \approx 2$) and the higher values of the interfacial region [3-5].

**Reference data.** ATcT-derived BDEs were calculated as $BDE_{298} = \Delta_f H^\circ_{298}(R\bullet) + \Delta_f H^\circ_{298}(H\bullet) - \Delta_f H^\circ_{298}(RH)$.

**Glycerol-based models.** The four extended conformations of the alkyl model were generated under the following constraints: no heavy atom of the sn-1 or sn-3 groups within 4.5 Å of C5-C10, a distance between C10 and glycerol C2 above 7 Å, and a heavy-atom RMSD above 1 Å between conformations. All double bonds of the sn-2 chain have the natural Z configuration, as does the vinyl ether of the alkenyl model, and they remained Z in all optimized structures. Structures with imaginary frequencies below $-50\ \mathrm{cm}^{-1}$ were displaced along the corresponding normal modes (maximum atomic displacement 0.35 Å) and re-optimized with tighter criteria (VeryTightOpt, VeryTightSCF), with the previous Hessian as the initial Hessian; optimizations that did not converge were restarted from the last geometry.

**Data processing and visualization.** Energies, vibrational frequencies and geometric parameters were extracted from the ORCA output files and processed with in-house Python scripts. Visualization of structures and molecular orbitals was performed in Avogadro 2.1.0 [6].

### II. Supplementary Tables

**Table S1.** Quantum-chemical calculations performed using ORCA.

| Calculation | Level of theory | Small models and reference molecules (Figure 1a-b) | Glycerol-based models (Figure 1c) |
| --- | --- | --- | --- |
| Conformer search | ETKDGv3 / MMFF94 | 9 molecules, 34 conformers | 3 models × 4 conformations |
| Geometry optimisation and frequencies | $r^2$SCAN-3c | 74 (34 RH, 40 R•) | 24 (12 RH, 12 R•) + 33 repeated |
| Single-point energy | DLPNO-CCSD($T_1$)/def2-TZVPP | 20 (9 RH, 11 R•) + H• | 21 (11 RH, 10 R•) + H• |
| Single-point energy | DLPNO-CCSD($T_1$)/def2-QZVPP | 20 (9 RH, 11 R•) + H• | – |
| Single-point energy | $r^2$SCAN-3c (gas phase), CPCM (water, ε = 4) | 60 (3 × 20) | 66 (3 × 22) + H• |
| Total | | 176 | 146 |

RH, closed-shell molecule; R•, radical; H•, hydrogen atom. Optimizations include the 13 structures that were discarded because of imaginary frequencies below $-50\ \mathrm{cm}^{-1}$. For the glycerol-based models, "repeated" refers to re-optimizations of structures with imaginary frequencies below $-50\ \mathrm{cm}^{-1}$ or with unconverged optimizations. H•: UHF energy in the same basis set. Closed-shell energies were calculated with UseFullLMP2Guess false; only these calculations are counted.

**Table S2.** Differences between the $BDE_{298}$ values (in kcal $\mathrm{mol}^{-1}$) of selected C–H bonds in the gas phase, at ε = 4 and in water, calculated from the values in Table 1. A positive value means that the first bond is stronger.

| Difference | Gas | ε = 4 | Water |
| --- | --- | --- | --- |
| C3′–H (O–$CH_3$ model) − bis-allylic C–H (PUFA model) | +9.03 | +8.78 | +8.69 |
| C3′–H (O–$CH_3$ model) − mono-allylic C–H | −0.33 | −0.63 | −0.75 |
| C3′–H: O–$C_2H_5$ model − O–$CH_3$ model | +0.05 | +0.04 | +0.04 |
| secondary alkyl C–H (*n*-hexane) − bis-allylic C–H (PUFA model) | +24.51 | +24.59 | +24.63 |
| bis-allylic C–H: PUFA model − 1,4-pentadiene | −1.09 | −1.10 | −1.11 |

**Table S3.** Calculated (DLPNO-CCSD($T_1$)/CBS//$r^2$SCAN-3c, gas phase), experimental and ATcT $BDE_{298}$ values (in kcal $mol^{-1}$) of the reference molecules. Errors are calculated minus reference values, obtained from unrounded calculated values; MSE and MAE are the mean signed and mean absolute errors.

| C–H bond | Calc. | Exp. | Calc. − exp. | ATcT | Calc. − ATcT |
| --- | --- | --- | --- | --- | --- |
| bis-allylic C3–H, 1,4-pentadiene | 76.2 | 76.6 ± 1.0 | −0.4 | – | – |
| primary allylic C3–H, propene | 87.8 | 88.8 ± 0.4 | −1.0 | 87.50 | +0.3 |
| C–H adjacent to O, dimethyl ether | 96.8 | 96.1 | +0.7 | 96.27 | +0.6 |
| secondary C2–H, propane | 98.9 | 98.6 ± 0.4 | +0.3 | 98.42 | +0.5 |
| primary C1–H, propane | 101.8 | 100.9 ± 0.5 | +0.9 | 101.35 | +0.5 |
| **MSE / MAE** | | | **+0.11 / 0.67** | | **+0.47 / 0.47** |

### III. Supplementary Figures

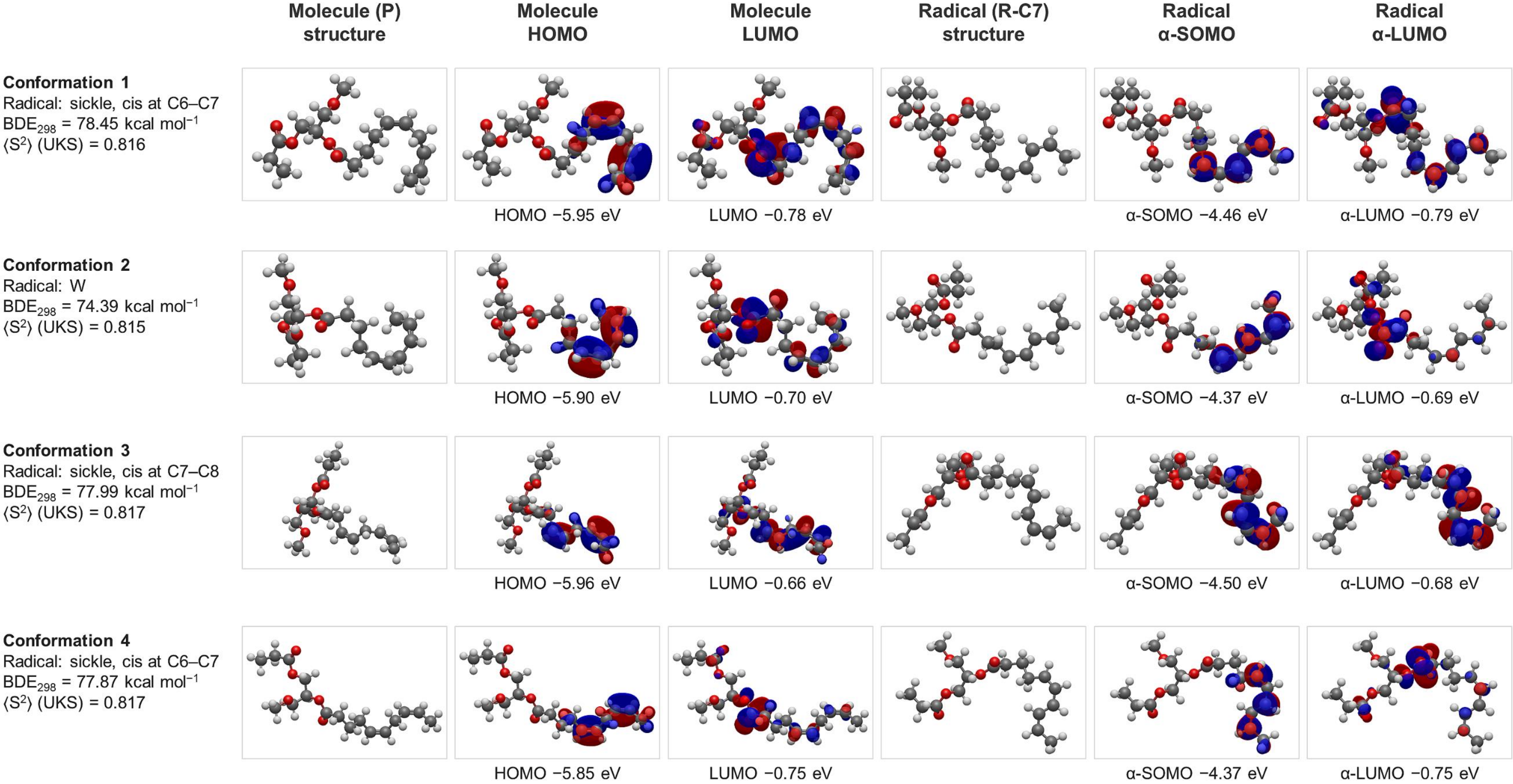


**Figure. S1. Structures and frontier Kohn–Sham orbitals of the diacyl glycerol-based model (sn-1 propanoyl ester) in the four starting conformations.** Each row shows one conformation: the parent molecule (P) with its HOMO and LUMO, and the radical formed by removal of a hydrogen atom from C7 (R-C7) with its α-SOMO and α-LUMO, the highest occupied and lowest unoccupied orbitals of α spin. The labels on the left give the shape of the pentadienyl radical (W, or sickle with the cis arrangement at C6–C7 or C7–C8), the $BDE_{298}$ of the C7–H bond (DLPNO-CCSD($T_1$)/def2-TZVPP, gas phase, kcal $mol^{-1}$) and $\langle S^2 \rangle$ of the radical (UKS). Orbital energies (eV) are from $r^2$SCAN-3c single-point calculations (RKS for molecules, UKS doublet for radicals). All four conformations are included in the final results. Isosurfaces are shown with positive and negative phases in *red* and *blue*.

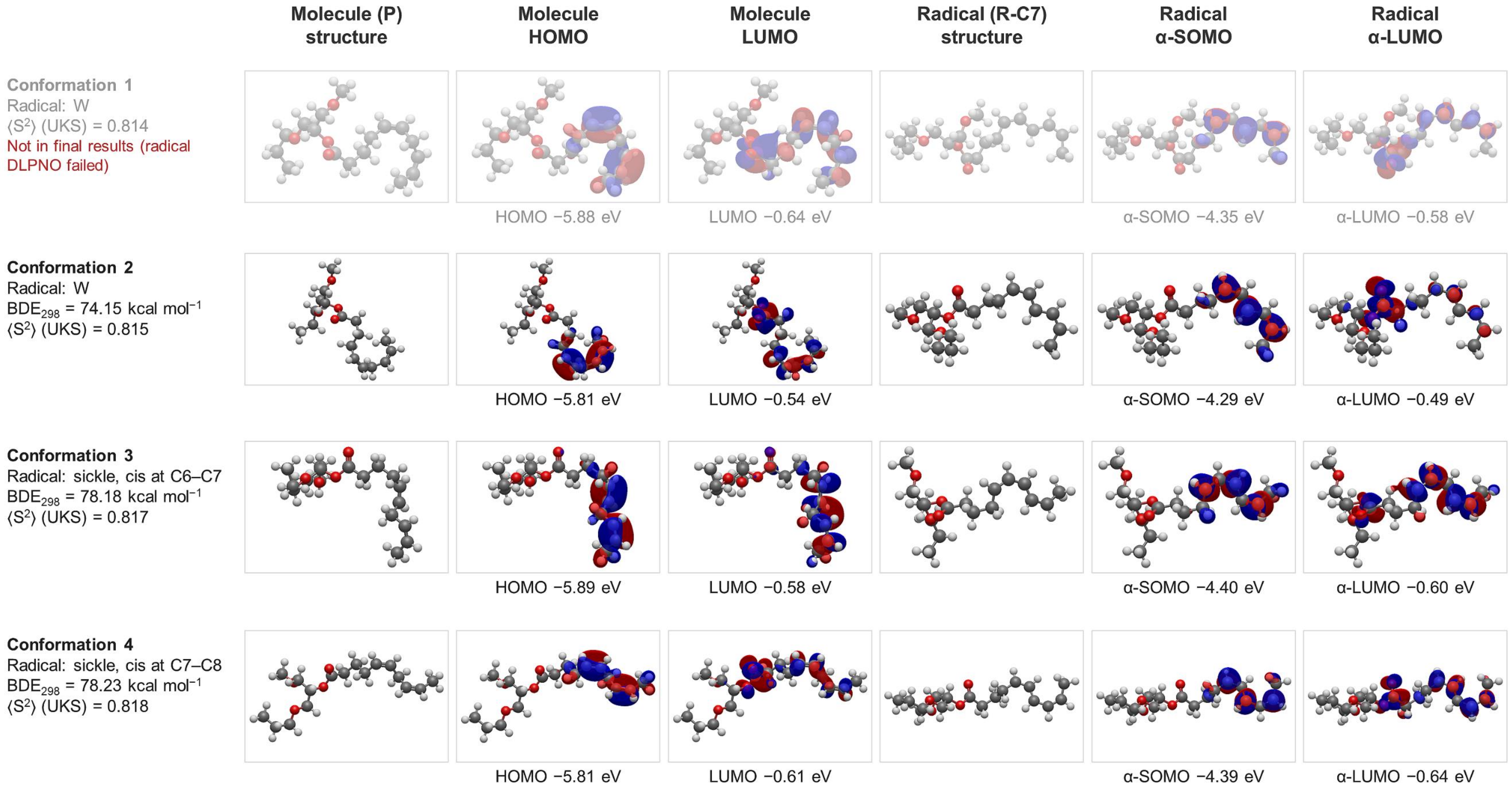


**Figure. S2. Structures and frontier Kohn–Sham orbitals of the alkyl glycerol-based model (sn-1 propyl ether) in the four starting conformations.** Panels and labels as in Figure S1. Conformation 1 (faded row) is not included in the final results: the DLPNO-CCSD($T_1$) calculation of its radical terminated with an error and was not repeated, because this conformation had no matched counterpart in the other models (the diacyl radical in conformation 1 is sickle-shaped, and conformation 1 of the alkenyl model was excluded; Figure S3).

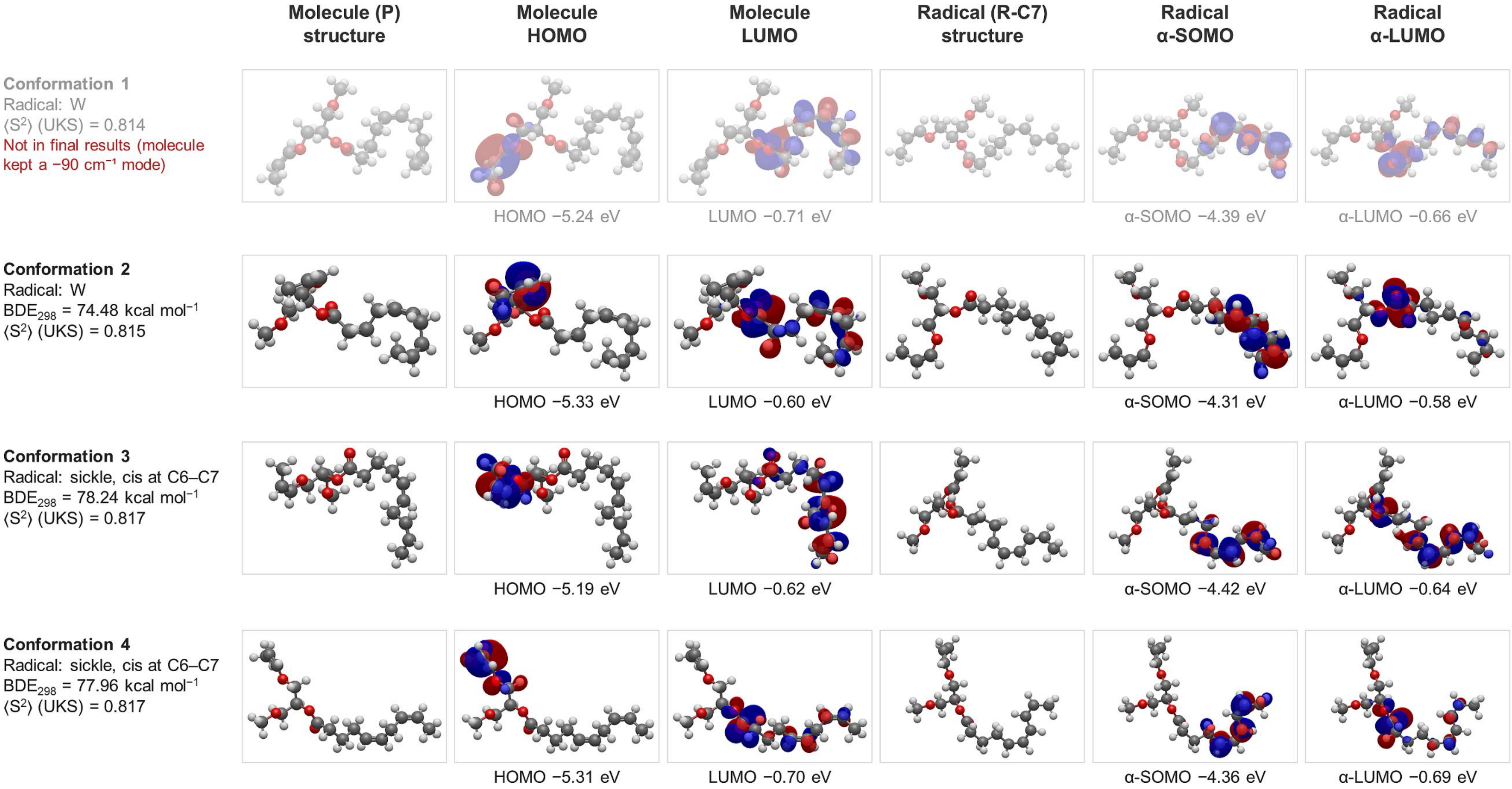


**Figure. S3. Structures and frontier Kohn–Sham orbitals of the alkenyl glycerol-based model (sn-1 (Z)-prop-1-enyl vinyl ether) in the four starting conformations.** Panels and labels as in Figure S1. Conformation 1 (faded row) is not included in the final results: after five optimization attempts, the parent molecule still had an imaginary frequency of 90i $cm^{-1}$, above the 50i $cm^{-1}$ threshold used in this work, so the structure is not an energy minimum.

### IV. Comparison of the experimental data with QM predictions

#### Determination of product yield ratios and their uncertainties from experimental data

To relate the calculated C–H bond dissociation enthalpies (BDEs) to experimentally observed lipid peroxidation, we reanalyzed the data for diacyl- and alkenyl-S-ETE-PE from our previous study [7]. We considered the amounts of S-HpETE-PE normalized to the corresponding lipid precursors (pmol per nmol of precursor). The data were previously published in [7] and shown as Figure 2b (15-LOX-1, DOPC liposomes), Figure 2d (15-LOX-2, DOPC liposomes), and Figure 2g (non-enzymatic peroxidation in DOPC liposomes). To ensure comparability across the three enzymatic systems, only the values obtained after 5 min of incubation were considered.

Non-enzymatic peroxidation was initiated by 2,2′-azobis(2,4-dimethylvaleronitrile) (AMVN), a lipophilic azo initiator that decomposes thermally to form carbon-centered radicals. The enzymatic peroxidation was driven by 15-lipoxygenase (15-LOX-1 or 15-LOX-2). The mean product yields and standard errors of the mean (SEM) used in the analysis are listed in **Table S4**. Only PE hydroperoxides were considered to retain the same lipid class and product type throughout the comparison.

**Table S4.** Experimental product yields used to calculate the ratios in Figure 4. Values are mean ± SEM (pmol $nmol^{-1}$ of precursor); *n* denotes the number of observations per group. The SEM values were calculated from the source data [7] using the sample standard deviation (*s*), SEM = $s/\sqrt{n}$.

| System | *n* | Diacyl-PE $\overline{P}_D \pm SEM$ | Alkenyl-PE $\overline{P}_A \pm SEM$ |
| --- | --- | --- | --- |
| AMVN, control | 3 | 0.723 ± 0.169 | 1.423 ± 0.024 |
| AMVN, treated | 3 | 26.543 ± 0.377 | 27.620 ± 0.758 |
| 15-LOX-2, HT22 | 3 | 62.267 ± 1.851 | 106.287 ± 6.555 |
| 15-LOX-1, DOPC | 3 | 84.453 ± 1.804 | 163.910 ± 3.606 |
| 15-LOX-2, DOPC | 4 | 73.665 ± 0.776 | 370.610 ± 4.495 |

The relative extent of peroxidation was expressed as the ratio of the mean normalized yields of alkenyl- and diacyl-S-HpETE-PE, denoted by $A$ and $D$, respectively:

$$R_{\mathrm{exp}} = \frac{A}{D} \qquad (\mathrm{S1})$$

For AMVN-induced peroxidation, we also calculated the ratio after subtracting the corresponding mean control yields (in the absence of AMVN):

$$R_{\mathrm{corr}} = \frac{\overline{P}_{A,t} - \overline{P}_{A,c}}{\overline{P}_{D,t} - \overline{P}_{D,c}} \qquad (\mathrm{S2})$$

Here, subscripts *t* and *c* denote AMVN-treated and control groups, respectively. The quantities in **Eq. S2** are mean normalized product yields, and the subscripts A and D denote alkenyl-PE and diacyl-PE.

Substitution of the means from **Table S4** into **Eqs. S1** and **S2** gives:

$$R_{\mathrm{exp}} = 1.041 \quad \text{and} \quad R_{\mathrm{corr}} = 1.015$$

Both ratios were retained to evaluate the effect of background correction on the comparison. The correction assumes additive background contributions and is not an independent experiment. For the enzymatic data, **Eq. S1** gives 1.94 (15-LOX-1, DOPC), and 5.03 (15-LOX-2, DOPC), without background subtraction.

We next estimated the standard error of the ratio of two independent mean product yields, $R = A/D$, using first-order uncertainty propagation [8]:

$$\mathrm{SEM}_R \approx R\sqrt{\left(\frac{\mathrm{SEM}_A}{A}\right)^2 + \left(\frac{\mathrm{SEM}_D}{D}\right)^2} \qquad (S3)$$

where $\mathrm{SEM}_A = s_A/\sqrt{n_A}$ and $\mathrm{SEM}_D = s_D/\sqrt{n_D}$, where $s$ denotes the sample standard deviation and $n$ the number of observations.

**AMVN without background correction:**

Using the mean product yields and SEMs from **Table S1**, we obtained:

$$\mathrm{SEM}_R = 1.041\sqrt{\left(\frac{0.758}{27.620}\right)^2 + \left(\frac{0.377}{26.543}\right)^2} = 0.032$$

$$\boldsymbol{R = 1.041 \pm 0.032}$$

**AMVN after background correction:**

Assuming independence of the treated ($t$) and control ($c$) groups, we first propagated the SEM values of the corrected mean product yields:

$$\mathrm{SEM}_{A,\mathrm{corr}} = \sqrt{\mathrm{SEM}_{A,t}^2 + \mathrm{SEM}_{A,c}^2} \quad \text{and} \quad \mathrm{SEM}_{D,\mathrm{corr}} = \sqrt{\mathrm{SEM}_{D,t}^2 + \mathrm{SEM}_{D,c}^2} \qquad (S4)$$

Substituting the experimental SEM values gives:

$$\mathrm{SEM}_{A,\mathrm{corr}} = 0.758$$

$$\mathrm{SEM}_{D,\mathrm{corr}} = 0.413$$

Using the corrected mean yields ($A = 26.19667$, $D = 25.82000$) and **Eq. S3**, we obtained:

$$\mathrm{SEM}_R = 1.015\sqrt{\left(\frac{0.758}{26.197}\right)^2 + \left(\frac{0.413}{25.820}\right)^2} = 0.034$$

$$\boldsymbol{R = 1.015 \pm 0.034}$$

Because the quantities analyzed here represent ratios of two experimentally determined mean product yields, the uncertainties associated with both experimental groups must be taken into account. The delta method was therefore used to propagate these uncertainties to the calculated ratios. Since ratios of positive quantities are multiplicative and their uncertainty may be asymmetric, confidence intervals (CIs) were constructed on the natural logarithmic scale and subsequently transformed back to the original ratio scale.

Given the small number of observations per group ($n = 3$–$4$), approximate 95% CIs for the ratios were calculated on the natural logarithmic scale using the Student’s $t$-distribution and effective degrees of freedom estimated by the Welch–Satterthwaite approximation [9, 10]. The standard error on the logarithmic scale follows directly from **Eq. S3**:

$$\mathrm{SE}_{\ln R} \approx \frac{\mathrm{SEM}_R}{R} = \sqrt{\sum_i v_i} \qquad \nu = \frac{(\sum_i v_i)^2}{\sum_i v_i^2 /(n_i - 1)} \qquad (S5)$$

Here, $\nu$ denotes the effective degrees of freedom estimated using the Welch–Satterthwaite approximation and $v_i = \mathrm{SEM}_i^2/M_i^2$ is the contribution of independent group $i$ to the estimated log-ratio variance. $SEM_i^2 = {s_i^2}/{n_i}$ is the estimated variance of the group mean, $s_i^2$ is the sample variance, $n_i$ is the number of observations in group $i$, and $M_i = A$ or $D$ for the corresponding lipid. For background-corrected ratios, the corrected mean yield of the corresponding lipid was used in the denominator for both the treated and the control group. Thus, two variance contributions were used for uncorrected ratios and four for background-corrected ratios.

The confidence limits were obtained by back-transformation:

$$\mathrm{CI}_{95\%} = \left[ R\, e^{-t_{0.975,\nu}\, \mathrm{SE}_{\ln R}}\, , R\, e^{t_{0.975,\nu}\, \mathrm{SE}_{\ln R}} \right] \qquad (S6)$$

Here, $t_{0.975,\nu}$ is the $97.5^{th}$ percentile of the Student's $t$-distribution with ν degrees of freedom.

**For AMVN without correction:** $\mathrm{SE}_{\ln R} = 0.031$, $\nu = 2.999$ and $t_{0.975,\nu} = 3.183$, giving:

$$\mathbf{CI_{95\%} = 1.0406\, \boldsymbol{e}^{\pm 3.183 \times 0.0309} = [0.943,\ 1.148]}$$

**For AMVN after background correction:** $\mathrm{SE}_{\ln R} = 0.033$, $\nu = 3.198$ and $t_{0.975,\nu} = 3.074$, giving:

$$\mathbf{CI_{95\%} = 1.015\, \boldsymbol{e}^{\pm 3.074 \times 0.033} = [0.917,\ 1.123]}$$

| AMVN experiment | Ratio ± propagated SE | Approximate 95% CI |
| --- | --- | --- |
| Without correction | 1.041 ± 0.032 | 0.943–1.148 |
| After background correction | 1.015 ± 0.034 | 0.917–1.123 |

The enzymatic ratios and their confidence intervals were calculated using **Eqs. S1, S3, S5** and **S6** in the same way, without background subtraction. All calculations were performed using the unrounded means and SEM values.

#### Kinetic basis for the comparison of experimental and theoretical ratios

In order to compare the experimental AMVN-induced lipid peroxidation data with the theoretical predictions based on C–H BDE values, it is necessary to establish a relationship between the experimentally measured normalized product yields and the propagation rate constants ($k_p$). For this purpose, we use the conventional kinetic model of lipid peroxidation to derive the conditions under which the alkenyl-to-diacyl product yield ratio can be approximated by the corresponding ratio of propagation rate constants.

In radical-chain lipid peroxidation, the transfer of a hydrogen atom from an oxidizable lipid (LH) to a peroxyl radical constitutes a propagation step. The resulting lipid radical reacts with molecular oxygen, regenerating a chain-carrying peroxyl radical:

$$LOO^{\bullet} + LH \xrightarrow{k_p} LOOH + L^{\bullet}$$

$$L^{\bullet} + O_2 \rightarrow LOO^{\bullet}$$

Under steady-state conditions, assuming bimolecular radical termination and propagation-dominated oxidation, the conventional rate law for oxygen consumption (shown as Eq. 3 in [11]) can be expressed in terms of the propagation rate ($r_p$) as:

$$r_p = k_p[\mathrm{LH}]\sqrt{\frac{R_i}{2k_t}} \qquad (\mathrm{S7})$$

where $k_p$ and $k_t$ are the propagation and termination rate constants, respectively, $R_i$ is the radical initiation rate, and $[LH]$ is the concentration of the oxidizable lipid.

Assuming that hydroperoxide formation is dominated by propagation and that hydroperoxide decomposition is negligible over the incubation period (a reasonable assumption due to the addition of chelating agents), the accumulation of lipid hydroperoxides (LOOH) can be approximated as follows:

$$\frac{d[LOOH]}{dt} \approx r_p$$

For an approximately constant propagation rate, integration over the incubation time $t$ gives:

$$\Delta[LOOH](t) \approx r_p t$$

where $\Delta[LOOH](t)$ denotes the increase in lipid hydroperoxide concentration during incubation.

In the experimental data analyzed here, the amounts of lipid hydroperoxides (HpETE-PEs) were normalized to their respective lipid precursors. Accordingly, the normalized product accumulation ($P$) can be then expressed as:

$$P = \frac{\Delta[LOOH](t)}{[LH]_0} \approx \frac{r_p t}{[LH]_0}$$

where $[LH]_0$ is the initial concentration of the oxidizable lipid.

Assuming negligible substrate depletion during incubation, i.e., $[LH] \approx [LH]_0$, substitution of **Eq. S7** gives:

$$P \approx \frac{k_p[LH]_0 t}{[LH]_0}\sqrt{\frac{R_i}{2k_t}}$$

The lipid concentration therefore cancels out, yielding

$$P \approx k_p t\sqrt{\frac{R_i}{2k_t}} \qquad (\mathrm{S8})$$

**Equation S8** indicates that the normalized hydroperoxide accumulation depends not only on the propagation rate constant but also on the incubation time and the kinetics of radical initiation and termination. Here, $P$ is expressed as a molar product-to-precursor ratio; conversion to pmol $nmol^{-1}$ introduces a common factor of 1000, which cancels in the alkenyl-to-diacyl ratio. The background-corrected AMVN ratio corresponds directly to the net accumulation in **Eq. S8**, and the uncorrected ratio was retained as a sensitivity comparison.

For two lipid systems, alkenyl (A) and diacyl (D), studied at the same incubation time, the ratio of normalized product accumulation can therefore be expressed as:

$$\frac{P_A}{P_D} \approx \frac{k_{p,A}}{k_{p,D}} \sqrt{\frac{R_{i,A}}{R_{i,D}}} \sqrt{\frac{k_{t,D}}{k_{t,A}}}$$

In the two lipid systems, we assume comparable effective radical initiation and termination kinetics. We also assume that the measured products represent comparable fractions of total hydroperoxide formation and that their stability and analytical recovery are comparable. Under these assumptions, this expression simplifies to:

$$\frac{P_A}{P_D} \approx \frac{k_{p,A}}{k_{p,D}} \quad \text{(S9)}$$

This approximation provides the basis for comparing the experimental AMVN-induced lipid peroxidation data with the relative propagation rate constants estimated from our quantum-chemical calculations.

AMVN is a lipophilic azo initiator that generates radicals upon thermal decomposition. While the effective initiation rate may also depend on the lipid environment, the use of comparable experimental conditions and lipid systems provides a rationale for assuming similar rates of radical initiation and termination. Both lipid systems were incubated under the same conditions (500 µM AMVN, 17 h, 37 °C). The decomposition of AMVN during the incubation lowers $R_i$ over time, but $R_i(t)$ is the same in both systems and cancels in **Eq. S9** even when the propagation rate is not constant. Both PE species contain the same sn-2 ETE chain, and our calculations indicate that the sn-1 linkage has little effect on the electronic structure of the pentadienyl radical (**Figure 3b-c**). This finding points to similar intrinsic electronic properties of the two carbon-centered lipid radicals but does not establish comparable termination kinetics of the corresponding lipid peroxyl radicals.

The relatively low yields of the measured hydroperoxides (approximately 2.7% relative to the amount of the lipid precursors) are consistent with limited substrate conversion. However, the available single-time-point measurements do not establish whether product accumulation remained linear throughout the incubation period. The comparison therefore relies on the assumptions of comparable initiation and termination kinetics, limited substrate depletion, predominantly propagation-driven hydroperoxide formation, and similar hydroperoxide stability in the two lipid systems.

#### BDE-based prediction of relative propagation rate constants

To estimate the effect of the sn-1 linkage on propagation, we used the empirical relationship between C–H BDE values and experimentally determined propagation rate constants reported by *Pratt et al.* [12]. Their regression was based on DFT-calculated BDE values and experimental rate constants for 20 substrates (coefficient of determination: $r^2 = 0.816$):

$$\log_{10} k_p = -0.219\,\text{BDE} + 18.9 \qquad \text{(S10)}$$

In **Eq. S10**, BDE is expressed in kcal $mol^{-1}$ and $k_p$ in $M^{-1}$ $s^{-1}$. Subtracting the equations for the alkenyl and diacyl models gives:

$$\log_{10} k_{p,A} - \log_{10} k_{p,D} = -0.219(\text{BDE}_A - \text{BDE}_D)$$

Defining $\Delta\text{BDE} = \text{BDE}_A - \text{BDE}_D$, we obtain:

$$R_{\text{QM}} = \frac{k_{p,A}}{k_{p,D}} = 10^{-0.219\Delta\text{BDE}} \qquad \text{(S11)}$$

For the glycerol-based models, the gas-phase $BDE_{298}$ of the bis-allylic C7–H bond was calculated at the DLPNO-CCSD($T_1$)/def2-TZVPP//$r^2$SCAN-3c level, as described in the Methods section. The BDE difference between the conformationally matched alkenyl and diacyl models is +0.09 kcal $mol^{-1}$ for both the W-shaped and the sickle-shaped pentadienyl radical.

Substitution into **Eq. S11** gives:

$$\boldsymbol{R}_{\mathbf{QM}} = \mathbf{10^{-0.219 \times 0.09}} = \mathbf{0.956}$$

Given the uncertainty of the calculated ΔBDE (about ±0.2 kcal $mol^{-1}$), the predicted ratio lies between about 0.86 and 1.06, i.e., the calculations predict no measurable effect of the sn-1 linkage on $k_p$. The relative decrease in $k_p$ can therefore be calculated as:

$$\left(1 - \frac{k_{p,A}}{k_{p,D}}\right) \times 100\% = (1 - 0.956) \cdot 100\% = 4.44\%$$

Thus, based on the calculated BDE difference, the propagation rate constant for the alkenyl model is predicted to be approximately 4.4% lower than that for the diacyl model. This prediction was obtained independently of the experimental AMVN data, without adjustment of the parameters reported by *Pratt et al.* [12].

**Table S5.** Ratios of mean S-HpETE-PE yields and intermediate quantities used to construct the approximate 95% CIs in Figure 4. The predicted propagation rate ratio is listed separately.

| System | Ratio | $SE_{\ln R}$ | $\nu$ | 95% CI |
| --- | --- | --- | --- | --- |
| AMVN, uncorrected | 1.041 | 0.03090 | 2.999 | 0.943–1.148 |
| AMVN, corrected | 1.015 | 0.03307 | 3.198 | 0.917–1.123 |
| 15-LOX-2, HT22 | 1.707 | 0.06847 | 2.882 | 1.366–2.133 |
| 15-LOX-1, DOPC | 1.941 | 0.03067 | 3.997 | 1.782–2.113 |
| 15-LOX-2, DOPC | 5.031 | 0.01607 | 5.885 | 4.836–5.234 |
| QM prediction | 0.956 | – | – | – |

The predicted ratio falls within the approximate 95% CIs of both AMVN estimates, although the central experimental values are slightly above unity and the predicted ratio is slightly below unity. With the continuum-corrected differences (**Table 2b**), the predicted ratio is 0.932–0.935 at ε = 4 and 0.925–0.929 in water. These values lie within the CI of the background-corrected ratio and slightly below the lower limit of the CI of the uncorrected ratio (0.943). The AMVN data are therefore compatible with the predicted small difference under the assumptions described above.

**Limitations.** The reported intervals describe experimental sampling uncertainty under an independence assumption and are approximate for the small sample sizes. The empirical BDE–$k_p$ relationship was not calibrated specifically for these phospholipids in membranes or for the present coupled-cluster protocol. Moreover, the calculated BDE difference refers to one bis-allylic position, whereas the experimental hydroperoxide yields reflect oxidation of the entire ETE chain (three bis-allylic positions). Neither the uncertainty of the calculated BDE difference nor the prediction error of **Eq. S11** is represented by the experimental CIs. Agreement within these intervals indicates consistency with the predicted small linkage effect, not quantitative validation of $k_p$ or proof of kinetic equivalence. Potential correlations between experimental groups were not assessed. The enzymatic ratios are included as a mechanistic contrast, not as estimates of elementary propagation rate constants. The AMVN concentration (500 μM) exceeded the total lipid concentration (200 µM). Initiator-derived peroxyl radicals may therefore contribute to hydrogen abstraction and to chain termination. These reactions involve the same bis-allylic C–H bonds in both lipids, but the ratio of yields may then not be strictly proportional to the ratio of $k_p$. After 17 h, the measured hydroperoxides represent net accumulation, so their partial decomposition cannot be excluded, although DTPA was present to chelate transition metals.
